# Effects of pH Variation on *Crithidia Bombi* Infection in *Osmia Lignaria*

**DOI:** 10.64898/2026.12.08.772385

**Authors:** Viraj Verma, Ali Alkhuder, Quinn S. McFredrick, Lyna Ngor

**Affiliations:** Department of Entomology, University of California Riverside, 165 Citrus Dr, Riverside, CA 92521, USA

## Abstract

Given the ecological and economic importance of insect pollinators such as *Osmia Lignaria* (Blue Orchard Bees), understanding host-parasite interactions is an important area of study. *Crithidia bombi* is a native parasite of bumble bees which has been shown to infect *O. lignaria* but that is also inhibited by an acidic environment. We investigated the potential effects of pH mediated nectars on the infectivity of these gut-dwelling parasites in *O. lignaria*. We used controlled feeding methods across 4 pH treatments in 2 experiments, each lasting approximately 7 days. Our results showed no statistically significant differences in *C. bombi* cell counts in *O. lignaria* across all pH treatments. This finding was consistent in the second experiment, which accounted for bee size as a factor, as well as in the combined data set, which was analyzed to increase statistical power. These findings indicate that nectar pH variation does not directly affect infection viability, possibly because the bee gut buffers acidic or basic diets. Future research should investigate the buffering capacity of the *O. lignaria* gut.

## INTRODUCTION

A multitude of environmental stressors, including habitat loss, pesticide exposure, climate change, and emerging pathogens, have synergistically driven declines in bee abundance and diversity (1). Among these threats, gut parasites such as *Crithidia bombi* have emerged as potential contributors to bee population declines, exacerbating existing vulnerabilities (2). *Crithidia bombi*, a trypanosomatid gut parasite (3), infects the digestive tract of bees, impairing physiological function (4). Understanding factors influencing the infection dynamics of *C. bombi* can be critical for devising targeted strategies to mitigate its impacts on bee populations.

In bumble bees, the gut microbiome can inhibit *C. bombi* infection (5), likely by lowering gut pH (6–8). Nectar, the primary carbohydrate source for bees, exhibits substantial variability in pH across plant species, ranging from highly acidic to neutral or basic (9). Furthermore, empirical studies suggest that certain pollinator species exhibit selective foraging behavior, favoring flowers with specific nectar chemistries that could provide health benefits (10, 11). Variability in nectar pH may modulate the growth of pathogens like *C. bombi*, potentially leading bees to self medicate with acidic nectar.

It remains unclear, however, whether an acidic nectar diet directly reduces *C. bombi* infection or if the bee host gut microbiome buffers against *C. bombi* infection. In our study we aim to address this gap by quantifying the effects of dietary pH on *C. bombi* infection dynamics in *O. lignaria*.

Our study centers specifically on *Osmia lignaria*, a solitary bee species of particular ecological and economic importance in North America. Unlike social bees, *O. lignaria* lacks the typical collective defenses afforded by eusociality, relying instead on individual resilience to withstand environmental challenges (12). *C. bombi* successfully infects and proliferates in *O. lignaria*, establishing it as a robust model for studying host-pathogen interactions across solitary bee taxa (13).

As gut microbes may inhibit *C. bombi* via gut acidification, we hypothesize that acidic nectar may create a gut environment inhospitable to the proliferation of *C. bombi*. We further predict that consumption of nectar with lower pH reduces *C. bombi* infection severity.

The objectives of this research were twofold: 1) To determine whether dietary pH influenced the proliferation and infectivity of *C. bombi* in *O. lignaria*. 2) To assess the potential for dietary modulation as an adaptive mechanism that mitigates pathogen load via measuring nectar consumption. By simulating a spectrum of nectar pH conditions representative of natural foraging environments, this study advanced our understanding of the ecological and evolutionary interactions between bees and their pathogens.

## MATERIAL AND METHODS

### PRELIMINARY EXPERIMENTS

Before conducting the main experiment, we performed two preliminary trials to 1) determine whether *Osmia lignaria* consumed sucrose solutions across different pH levels and 2) confirm the infectivity of two *Crithidia bombi* strains under experimental conditions using sucrose solutions.

For the feeding trial, we prepared sucrose solutions adjusted to pH 3.5, 4.0, 7.0, and 8.0 to simulate the range of nectar pH encountered by foraging bees (14). We housed male and female *O. lignaria* individually and provided the pH-adjusted sucrose solutions ad libitum. We weighed the feeders before and after 24 hours to estimate solution consumption. We observed feeding across all tested pH levels, confirming that bees consumed the solutions under the experimental conditions.

For the infectivity trial, we thawed cryopreserved stocks of two *C. bombi* strains (*Cld* and *IL*) and cultured them in FP/FB media (15). We inoculated a subset of *O. lignaria* with each strain using a sucrose solution containing 2,000 cells/μL. Seven days after inoculation, we dissected the bees and examined their gut samples using a hemocytometer. We observed active, motile *C. bombi* cells following inoculation with both strains, confirming their infectivity under the experimental conditions.

### EXPERIMENTAL DESIGN

We evaluated the impact of dietary pH on *Crithidia bombi* infection dynamics in *Osmia lignaria*. A total of 96 bees were assigned to four dietary pH treatments across two experimental blocks, with 40 bees in Block 1 and 56 bees in Block 2. Infection-count data were available for 67 bees, including 34 from Block 1 and 33 from Block 2 (Table 1). The four treatments consisted of: 1) Neutral (pH 7), representing standard nectar conditions; 2) Mildly acidic (pH 4), reflecting common acidic nectars; 3) Highly acidic (pH 3), simulating extreme nectar acidity; and 4) Basic (pH 8), exploring potential effects of alkalinity. Block 2 additionally included wing-length measurements to account for potential variability in feeding behavior and infection intensity associated with body size. We monitored bee survival daily throughout the eight-day experimental period. Of the 40 bees in Block 1, six died before Day 8, while 23 of the 56 bees in Block 2 died before Day 8. The remaining 67 bees survived through the end of the experiment.

**Table 1.** *Osmia lignaria* sample size across dietary pH treatments and experimental blocks.

| Treatment (pH) | Block 1 | Block 2 | Total |
|---|---|---|---|
| Three (acidic) | 8 | 8 | 16 |
| Four (mildly acidic) | 10 | 6 | 16 |
| Seven (neutral) | 7 | 10 | 17 |
| Eight (basic) | 9 | 9 | 18 |
| Total | 34 | 33 | 67 |

### PREPARATION, CULTURE & DILUTION

We prepared 30% (w/v) sucrose solutions as the dietary medium for the bees and adjusted them to four pH levels (3, 4, 7, and 8). To prepare the acidic treatments (pH 3 and 4), we added lactic acid incrementally to the sucrose solutions and verified the final pH using a calibrated pH meter. For the basic treatment (pH 8), we added 1 M NaOH incrementally until we reached the target pH. We left the neutral control solution unaltered at its natural pH of approximately 7. We autoclaved the solutions and stored them under sterile conditions to prevent contamination. We filled individual feeder tubes with 2 mL of the assigned dietary pH solution and weighed the feeders before and after each feeding period to estimate solution consumption.

We thawed cryopreserved stocks of the Cld and IL strains of *Crithidia bombi* and cultured them in FP/FB media to achieve an initial stock concentration exceeding 500,000 cells/μL. We diluted the cultures to a final concentration of 2,000 cells/μL for inoculation. We administered 10 μL of *C. bombi* inoculum containing 0.1% red food dye to each bee to visually confirm ingestion. Following inoculation, we provided each bee with a feeder tube containing 2 mL of its assigned dietary pH solution.

### INOCULATION PROCEDURE

Before inoculation, we subjected bees to a 24-hour starvation period to increase feeding motivation. We housed each bee individually in a cup cage and administered 10 μL of *Crithidia bombi* inoculum (2,000 cells/μL) in a sucrose solution containing 0.1% red food dye to visually confirm ingestion. Following inoculation, we provided each bee with a feeder tube containing 2 mL of its assigned dietary pH solution for the remainder of the experiment. We monitored bees daily for survival and pH nectar consumption rates. We replaced feeders every two days and recorded their weights before and after feeding to estimate solution consumption. We also observed red fecal matter as an indirect indication of inoculum ingestion.

### INFECTION ASSESSMENT & STATISTICAL ANALYSIS

At the end of the eight-day experimental period, we euthanized and dissected the bees. We homogenized each bee’s midgut in a microcentrifuge tube using a pestle and examined the homogenate under a microscope. We quantified *Crithidia bombi* infection intensity using a hemocytometer by counting parasite cells in three individual squares within a 4 × 4 grid. We averaged the three counts and divided the mean by the volume of each counted square (0.004 μL) to calculate parasite concentration (cells/μL).

We used analysis of variance (ANOVA) in R (16) to evaluate the effects of dietary pH on *Crithidia bombi* infection intensity, measured as cells/μL. We first performed separate one-way ANOVAs for Block 1 (n = 34) and Block 2 (n = 33), with dietary pH as a categorical predictor. We then combined data from both blocks (n = 67) in an additive ANOVA model including dietary pH and experimental block as predictors. Additionally, for a subset of bees in Block 2 with available wing-length measurements (n = 28), we fitted a linear model including dietary pH as a categorical predictor and wing length (cm) as a continuous covariate. The effects of dietary pH and wing length were evaluated while accounting for the other predictor. Statistical significance was assessed at α = 0.05. We also used a one-way ANOVA to compare estimated dietary pH solution consumption (g) among the four pH treatments using data from both experimental blocks (n = 67).

For survival analysis, we used Kaplan–Meier estimates to assess bee survival probability over the eight-day experimental period. We included all 96 bees (40 in Block 1 and 56 in Block 2) and recorded deaths occurring before Day 8 as events. We right-censored bees that survived through Day 8 and compared survival between experimental blocks using a log-rank test with the *survival* package (17). Figures were generated using *ggplot2* (18), with Kaplan–Meier survival curves and risk tables produced using *survminer* (19).

## RESULTS

Dietary pH did not significantly affect *Crithidia bombi* infection intensity in *Osmia lignaria* in either experimental block. In Block 1 (n = 34), parasite cell counts did not differ significantly among the four dietary pH treatments (F(3,30) = 0.332, p = 0.802). Similarly, no significant effect of dietary pH was detected in Block 2 (n = 33; F(3,29) = 1.279, p = 0.300). When data from both blocks were combined (n = 67), neither dietary pH (F(3,62) = 0.628, p = 0.600) nor experimental block (F(1,62) = 0.907, p = 0.345) significantly affected parasite cell counts (Fig. 1).

**Figure 1.**
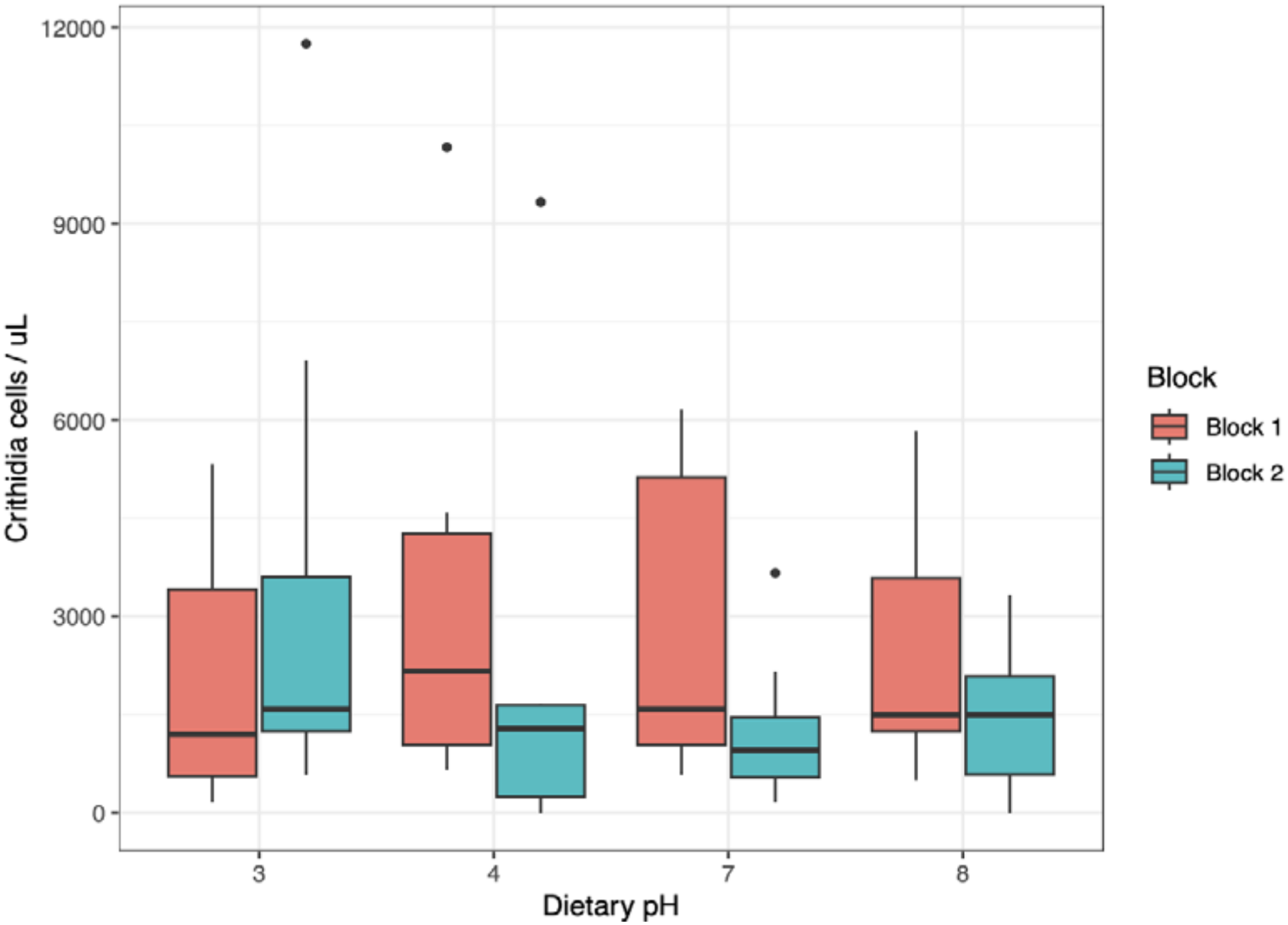
Infection intensity by pH and experimental block. *Crithidia bombi* infection intensity in *Osmia lignaria* across four dietary pH treatments (3, 4, 7, and 8) in two experimental blocks. Boxplots show the median, interquartile range, whiskers extending to 1.5 times the interquartile range, and outliers. We included 34 bees from Block 1 and 33 bees from Block 2. Neither dietary pH (F(3,62) = 0.628, p = 0.600) nor experimental block (F(1,62) = 0.907, p = 0.345) significantly affected infection intensity.

For the subset of 28 bees in Block 2 with wing-length measurements, dietary pH remained nonsignificant after accounting for wing length (F(3,23) = 1.462, p = 0.251). Wing length was also not significantly associated with parasite cell counts after accounting for dietary pH (F(1,23) = 2.583, p = 0.122). Even though natural nectar pH varies significantly, ranging from 4.2 in species such as *Zauschneria garrettii* to 8.5 in certain *Rhododendron* species (14), which raises the possibility that bees, including *Osmia lignaria*, may select floral resources based partly on nectar pH, we detected no statistically significant differences in *Crithidia bombi* infection intensity among dietary pH treatments, suggesting that variation in dietary pH did not measurably alter parasite loads under the experimental conditions.

Across all dietary pH treatments, mean *C. bombi* cell counts were 2,656.86 cells/μL in Block 1 (n = 34) and 1,994.44 cells/μL in Block 2 (n = 33) (**Fig. 1**). Mortality was higher in Block 2, with 23 of 56 bees (41.1%) dying before Day 8, compared to 6 of 40 bees (15.0%) in Block 1. Each experimental block lasted eight days, with feeding solutions replaced every other day. We measured wing length in a subset of 28 bees from Block 2, with a mean length of 0.7607 cm.

Consumption of dietary pH treatment solutions did not differ significantly among the four pH treatments when data from both experimental blocks were combined (n = 67; F(3,63) = 1.996, p = 0.124; **Fig. 2**). Further, Kaplan–Meier survival analysis revealed a significant difference in survival between experimental blocks (log-rank test, χ^2^ = 6.16, df = 1, p = 0.013; **Fig. 3**), with Block 2 showing lower survival probability (58.9%) than Block 1 (85.0%) at the end of the eight-day experimental period. Overall survival was 69.8%, with 67 of 96 bees surviving through Day 8 (**Supplementary Fig. S1**).

**Figure 2:**
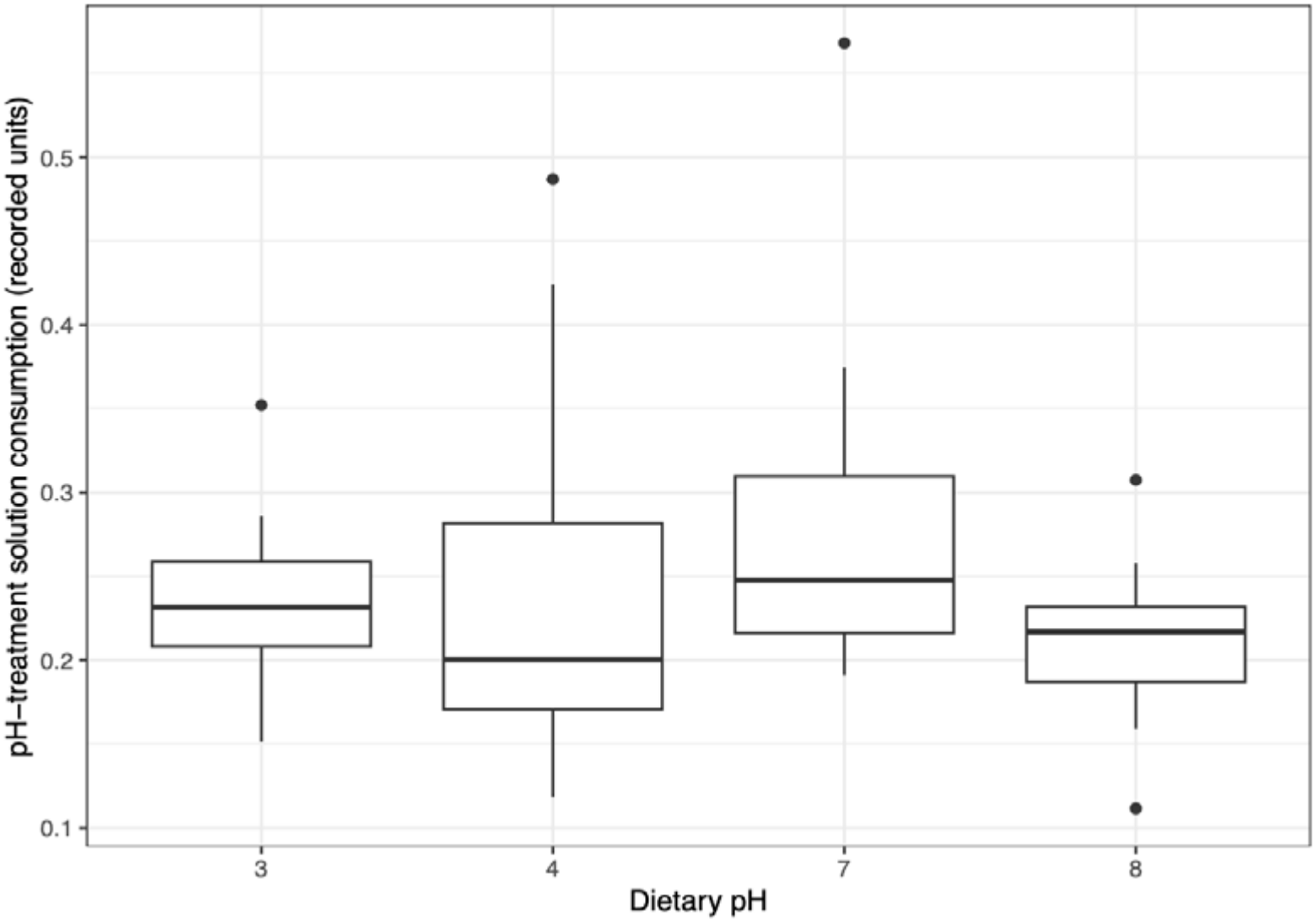
Dietary pH treatment solution consumption in *Osmia lignaria*. Estimated consumption of dietary pH treatment solutions (g) by *Osmia lignaria* across four pH treatments (3, 4, 7, and 8) in two experimental blocks (n = 67). We estimated consumption from the difference between initial and final feeder weights. Boxplots show the median, interquartile range, whiskers extending to 1.5 times the interquartile range, and outliers. Dietary pH did not significantly affect estimated solution consumption (ANOVA, F(3,63) = 1.996, p = 0.124).

**Figure 3:**
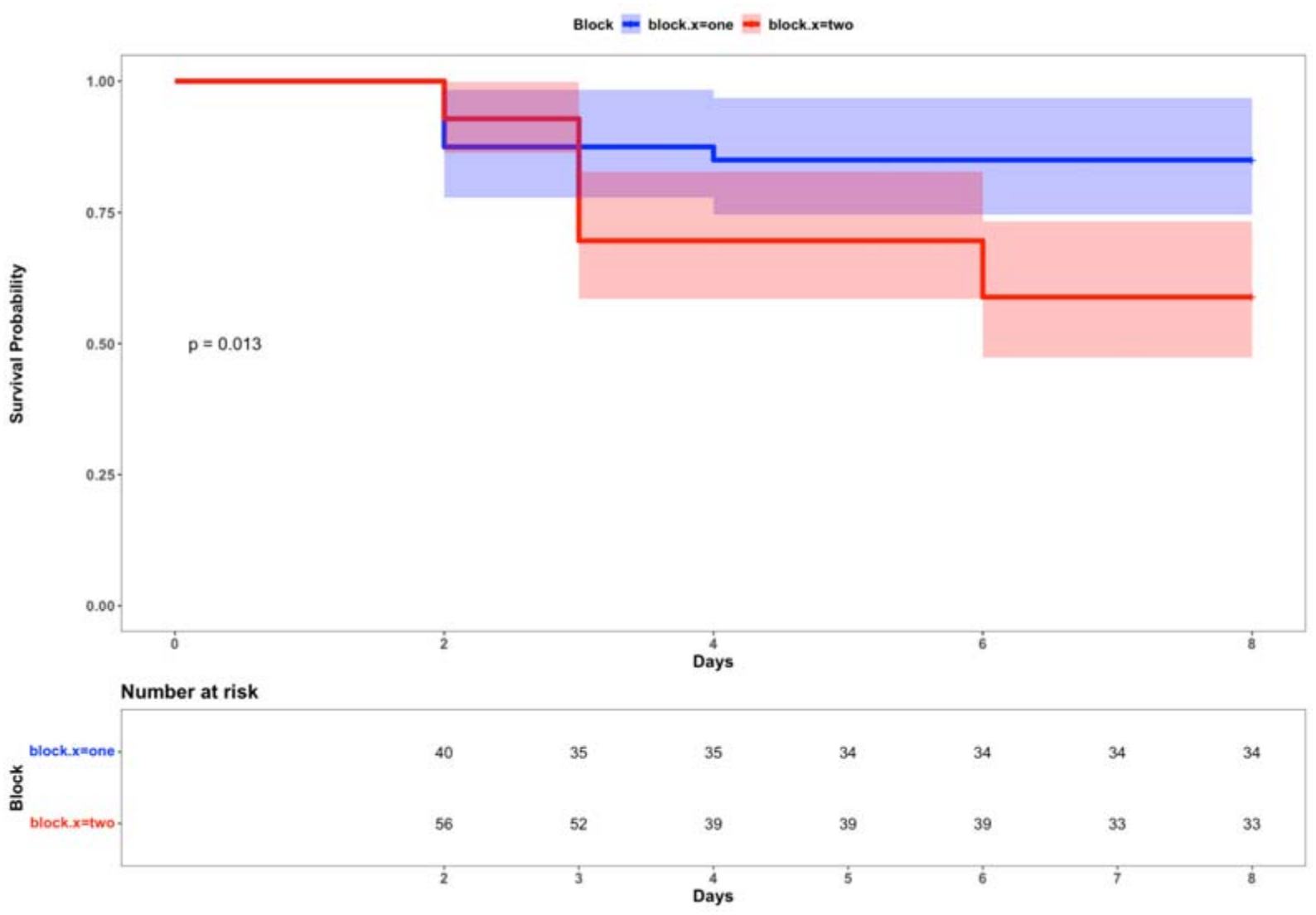
Kaplan–Meier survival curves by experimental block. Kaplan–Meier survival curves for *Osmia lignaria* during the eight-day experimental period in Block 1 (n = 40) and Block 2 (n = 56). Shaded regions represent 95% confidence intervals. Bees surviving through Day 8 were right-censored. Survival differed significantly between experimental blocks (log-rank test, χ^2^ = 6.16, df = 1, p = 0.013), with final survival probabilities of 85.0% and 58.9% in Blocks 1 and 2, respectively.

## DISCUSSION

Previous studies have characterized the gut microbiome of *Osmia lignaria* (20). Although we provided locally collected flowers during the experiment to encourage feeding and simulate natural conditions, our rearing conditions may have influenced the bees’ gut microbial communities. For example, these conditions may have affected the establishment of bacteria such as *Lactobacillus* (20), potentially influencing host–parasite interactions. However, because we did not characterize the gut microbiome in this experiment, we cannot determine whether differences in microbial communities contributed to the observed infection intensities.

The gut environment of *Osmia lignaria* may buffer against changes in dietary pH. If consuming acidic or basic nectar does not substantially alter gut pH, *Crithidia bombi* may experience similar conditions regardless of the pH of the consumed solution. However, because we did not measure gut pH, we cannot determine whether physiological buffering contributed to the lack of significant differences in parasite cell counts. Future studies could directly measure gut pH after bees consume nectar solutions of varying acidity to evaluate this possibility. Further, our sample sizes also limited our ability to detect differences in infection intensity among dietary pH treatments. Although we initially included 96 bees across two experimental blocks (40 in Block 1 and 56 in Block 2), we obtained infection-count measurements for 67 bees, 34 and 33 respectively. These reduced sample sizes may have limited our statistical power to detect smaller treatment effects.

Previous research has demonstrated that *Crithidia bombi* can infect *Osmia lignaria* (13), but we still know relatively little about the factors that influence infection intensity in this host. Our findings suggest that dietary pH alone may not strongly influence parasite loads under the conditions we tested, highlighting the need to investigate other host-associated factors. Future studies could examine how the *O. lignaria* gut microbiome influences *C. bombi* infection and whether specific microbial communities contribute to resistance against gut parasites. Such research could help clarify the role of gut microbes in shaping host–parasite interactions across bee species.

Expanding the range of pH levels tested in subsequent studies may help identify thresholds at which pH exerts a significant effect on parasite viability. This would contribute to understanding how environmental variations influence host-pathogen dynamics. Additionally, increasing sample sizes in future experiments is critical to enhance statistical power and the generalizability of findings.

Future studies could test a broader range of dietary pH levels to determine whether particular conditions influence *Crithidia bombi* infection intensity in *Osmia lignaria*. Studies with larger sample sizes could also improve our ability to detect smaller treatment effects. Together with investigations of gut pH and microbial communities, these approaches could clarify how dietary conditions and host-associated factors shape parasite infections. Understanding these interactions may also provide insight into *C. bombi* infections across other bee hosts and inform efforts to mitigate parasite impacts on wild bees.

## CONCLUSION

Our findings suggest that nectar pH alone does not significantly alter *Crithidia bombi* infection in *O. lignaria*, raising the possibility that the gut environment buffers against external pH changes. This points toward more nuanced mechanisms shaping infection dynamics, such as the role of the gut microbiome or other host physiological factors. Building on this, future studies could directly measure gut pH after feeding on nectars of varying acidity, or characterize the microbial community to see how it contributes to parasite resistance or persistence. These directions are compelling because they move beyond the potential findings of an increased sample size, and instead probe the nuanced interactions between host, pathogen, and environment. Ultimately, clarifying how *O. lignaria* copes with non-native parasites under realistic ecological conditions may provide broader insight into pollinator resilience and inform strategies to safeguard pollinator health.

## ACKNOWLEDGMENTS

We thank the members of the McFredrick Lab for their assistance with experiments, data analysis, and valuable discussions. We also acknowledge the support and resources provided by the Entomology Department and the University of California, Riverside as a whole, which made this work possible.

