## supplementary figure for "Effects of pH Variation on *Crithidia Bombi* Infection in *Osmia Lignaria*"

**Supplementary materials:**

**Figure S1: Overall survival**

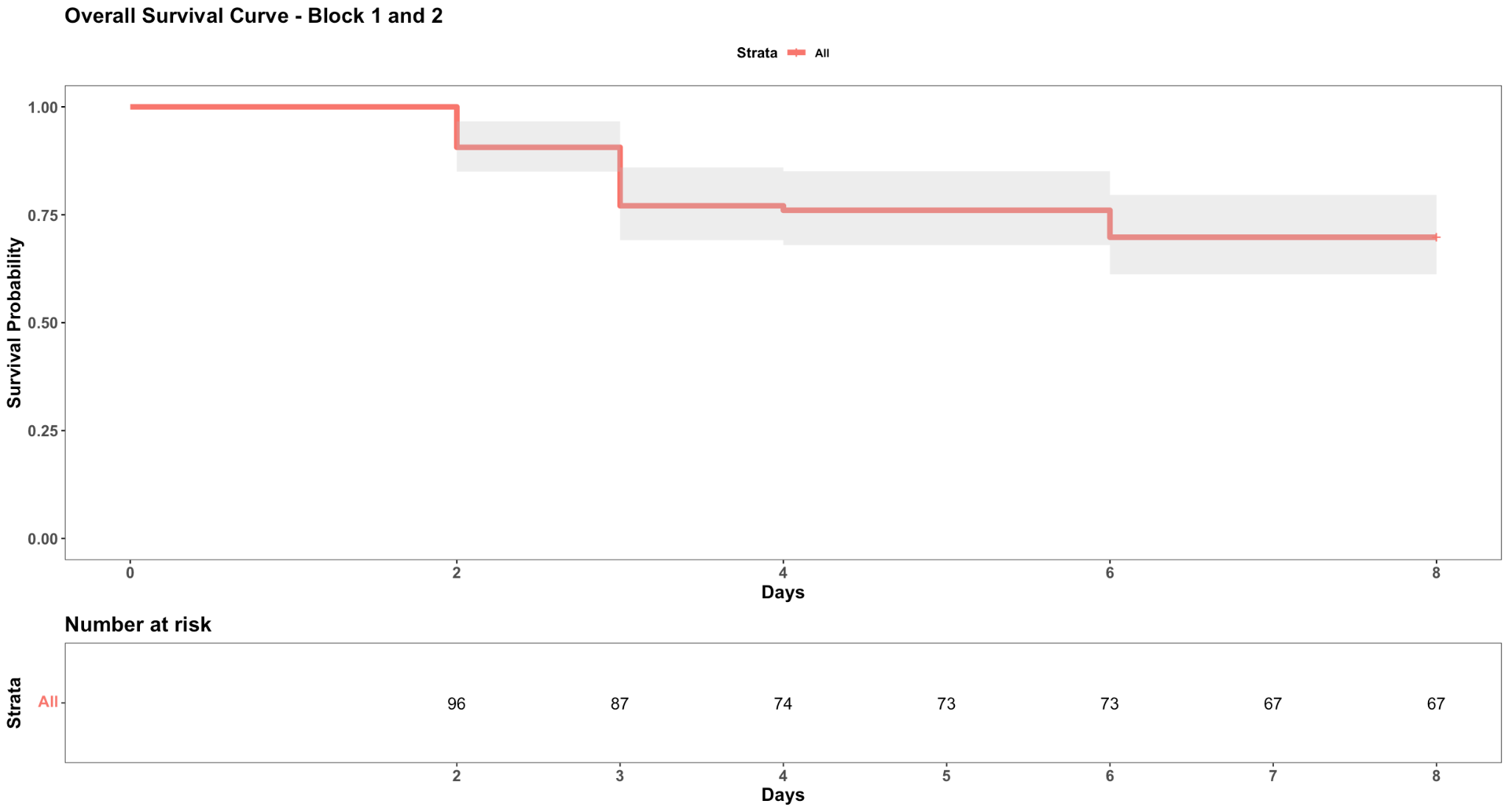

Figure S1. Overall Kaplan–Meier survival curve for 96 *Osmia lignaria* individuals across two experimental blocks. Shaded regions represent 95% confidence intervals. Bees surviving through Day 8 were right-censored. Overall survival probability was 69.8% at the end of the experimental period.
